# A Scalable, Gene-Centric Framework for Tracking *bla*_KPC_ Dissemination

**DOI:** 10.64898/2026.12.14.773100

**Authors:** Max Docherty-Kenny, Matthew Roughan, Oliver Williams, Bastien Llamas, Anna E. Sheppard

## Abstract

Antimicrobial resistance (AMR) poses a major threat to public health and is driven by the widespread dissemination of AMR genes among microorganisms via mobile genetic elements. Current transmission models rely largely on vertical inheritance and chromosomal variation, limiting their ability to account for horizontal gene transfer. Although plasmid-based analyses partially address this limitation, they cannot adequately capture genes that frequently mobilise between plasmids within cells. To overcome this, we developed a novel methodology to track AMR gene dissemination through analysis of the genomic context surrounding an AMR gene. By treating the gene itself as the unit of inheritance, bacterial genome sequences can be analysed and compared based on shared AMR gene context, enabling the detection of gene mobility and transmission relationships between isolates.

The *bla*_KPC_ gene was investigated because it encodes a clinically important carbapenemase and is commonly associated with the active Tn*4401* transposon. Frequent mobilisation of *bla*_KPC_ between plasmids and bacterial species in some settings makes transmission difficult to resolve without extensive manual investigation. Using a globally distributed collection of publicly available bacterial genomes containing *bla*_KPC_, we developed a scalable framework to measure evolutionary distance between isolates using *bla*_KPC_ as the unit of inheritance. Evolutionary distance was defined using variation in Tn*4401*, including both single nucleotide and structural variation, together with variation in the genomic regions flanking the transposon, termed *genomic context distance*. Distances derived from these variants were visualised as networks, with clusters of isolates with identical *bla*_KPC_ genomic contexts visually spaced using an additional repulsive force. The methodology was validated using published *bla*_KPC_ outbreak datasets, demonstrating its accuracy, scalability, and applicability in real-world epidemiological investigations.

**Impact Statement:** Antimicrobial resistance (AMR) is a major public health crisis responsible for millions of deaths worldwide each year. This study presents a novel methodology for tracking dissemination of *bla*_KPC_, a clinically important AMR gene that confers carbapenem resistance in bacteria. Rather than relying on bacterial lineage or plasmid inheritance, the approach considers the genomic context surrounding *bla*_KPC_ to define a new measure of relatedness between bacterial isolates, termed *genomic context distance*. This provides a gene-centred framework for tracking AMR transmission that remains robust despite horizontal gene transfer.

The methodology is based on a detailed characterisation of evolutionary variation within Tn*4401*, a mobile transposon commonly carrying *bla*_KPC_, including both structural variation and changes in genomic insertion context. By quantifying these evolutionary signals, the framework enables scalable analysis of AMR gene dissemination across diverse bacterial populations. This study demonstrates and enhances the value of gene-based surveillance approaches for understanding and monitoring AMR spread. Improved resolution of AMR transmission dynamics has the potential to strengthen surveillance, inform infection control strategies, and ultimately reduce the burden of drug-resistant infections.

## Introduction

Antimicrobial resistance (AMR) is an escalating public health crisis driven by the increasing prevalence of bacterial strains resistant to antibiotic treatment, alongside a marked slowdown in the development of novel antimicrobial therapies. In 2021 alone, bacterial AMR contributed to an estimated 4.71 million deaths worldwide, with this number projected to rise to 8.22 million annually by 2050 (1). As a result, AMR surveillance has been identified by the World Health Organization (WHO) as a critical component of national and international strategies to mitigate the spread of resistance (2). AMR surveillance encompasses the tracking and analysis of resistance dissemination across global populations, as well as outbreaks on both a national and local level. Effective surveillance enables the implementation of targeted infection control measures and informs broader public health policy aimed at limiting the spread of AMR (2, 3). A detailed understanding of the mechanisms underlying AMR dissemination is therefore essential for the development of effective surveillance and intervention strategies.

Horizontal gene transfer (HGT) plays a central role in the dissemination of AMR genes between bacteria. Plasmids mediate intercellular transfer through conjugation, allowing genetic material, including AMR determinants, to move between bacterial strains and species independently of chromosome lineage (4). In addition to intercellular transfer, AMR genes may also undergo intracellular mobilisation through association with mobile genetic elements (MGEs) such as transposons and integrons (5). These elements enable AMR genes to relocate between genomic contexts within a bacterium, including movement between plasmids and chromosomal loci (6). Together, intra- and intercellular mobility create highly dynamic patterns of AMR dissemination in which antibiotic resistance may appear independently of bacterial phylogeny or previously identified resistance plasmids (7).

This mobility of AMR genes presents a major challenge for epidemiological surveillance because the mechanisms underlying resistance acquisition are often difficult to resolve (8). Conventional outbreak investigation methods, including phylogenetic analysis, rely on genomic similarity between bacterial isolates to infer transmission relationships (3, 9). However, these approaches become less informative when AMR dissemination is driven by plasmid-mediated HGT rather than vertical inheritance (10). To address this limitation, plasmid tracking approaches have been developed to identify dissemination of resistance-associated plasmids between different bacteria (11). Yet plasmid-based analyses are themselves complicated by intracellular AMR gene mobility (12). AMR genes capable of moving independently between plasmids may become dissociated from previously identified resistance vectors, limiting the utility of plasmids as stable epidemiological markers. Consequently, there remains a need for surveillance methodologies capable of tracking AMR gene dissemination while accounting for both intercellular and intracellular mobility (13).

The *bla*_KPC_ gene represents an important candidate for investigating AMR dissemination. *bla*_KPC_ encodes a carbapenemase enzyme that confers resistance to last-line carbapenem antibiotics. It is predominantly found in carbapenem-resistant *Enterobacterales*, which are classified by the WHO as critical priority pathogens (14, 15). *bla*_KPC_ is commonly located within the active transposon Tn*4401*, which exists in multiple structural isoforms typically defined by deletions relative to the ancestral Tn*4401*b isoform (16, 17). The mobility and replicative activity of Tn*4401* facilitates dissemination of *bla*_KPC_ across diverse genomic locations, including conjugative plasmids (18). This extensive mobility makes *bla*_KPC_ a suitable target for the development of methodologies aimed at tracking mobile AMR genes. Previous work has been done to track the mobility of *bla*_KPC_, using the co-occurrence of plasmid and transposable elements within isolates to infer the directionality of resistance gene movement (19). However, this method relies on plasmid typing to define shared genomic context, limiting its resolution to the level of plasmid replicon type, rather than individual gene contexts.

Here, we present a novel network-based framework for characterising the genomic context of *bla*_KPC_ in bacterial isolates. Rather than treating the host bacterium or plasmid as the primary unit of inheritance, this approach uses the genomic context surrounding *bla*_KPC_ alone to investigate evolutionary relationships between isolates. By analysing variation within Tn*4401* and its flanking genomic regions, the methodology enables scalable tracking of *bla*_KPC_ dissemination while accounting for both plasmid-mediated transfer and intracellular mobility. This provides a gene-centred approach to AMR surveillance that reduces reliance on extensive manual curation and improves the resolution of highly mobile resistance dissemination pathways.

## Methods

### Global Dataset Acquisition

A dataset of globally distributed bacterial genomes was accessed from a 2018 snapshot of the European Nucleotide Archive published by Blackwell et al. (20). This snapshot was queried using COBS version 0.1.2 with default parameters to search for any genome containing the *bla*_KPC_ gene (21). A multiFASTA file of 169 alleles of *bla*_KPC_ was used for this query, with all available *bla*_KPC_ allele sequences taken from CARD, NCBI RefSeq, and NCBI GenBank searches, accessed in October 2023 (22–24). A list of the sequences used can be found in Supplementary Table S1. From this output of 5388 BioSample accessions, analysis was restricted to include only Illumina paired-end WGS datasets from genomic DNA. To achieve this, sample metadata for all bacterial samples was retrieved using the ENA Portal API. Filtering was then performed to retain datasets where instrument_platform=ILLUMINA, library_layout=PAIRED, library_strategy=WGS and library_source=GENOMIC or GENOMIC SINGLE CELL. Of the 5388 BioSample accessions obtained in the previous step, 5311 (98.6%) had SRA run accessions that passed these filters. For simplicity, analysis was further restricted to use a single run accession per sample, choosing the lexicographically highest run accession in each case to prioritise more recent sequencing. This list of run accessions was then used to download paired-end FASTQ files from the NCBI, using the NCBI SRA Toolkit version 3.0.7 (25). prefetch and fasterq-dump from this toolkit were used to obtain these files, 25 of which were unable to be used due to low read depth causing incompatibility with TETyper. Removing these filtered the dataset to 5286 isolates.

### TETyper Analysis

The TETyper pipeline v1.1 was used to identify variation in the genomic context of *bla*_KPC_ across the global dataset (17). This was done using a Tn*4401*b reference (CP017937.1, positions 39614-29609 (26)), the ancestral variant of Tn*4401*, the transposon that *bla*_KPC_ is most commonly found on (17). Using this reference, TETyper was used to look for variation from Tn*4401*b in each isolate, in the form of SNPs and deletions relative to the reference, as well as the 30bp regions flanking the transposon. The flank length was specified as 30bp, using the parameter “--flank-len 30”. 280 isolates from the global dataset were determined to be missing PHRED scores and required the additional TETyper parameter “--spades_params ‘--phred-offset 33’” to specify the PHRED offset. Other parameters were default. The results of this analysis can be seen in Supplementary Table S2. To aid subsequent analysis, we developed TETyper v1.2, which has a number of useability improvements while maintaining the same underlying algorithm as v1.1. TETyper v1.2 was used for analysis of the outbreak datasets described below.

Within the global dataset of 5286 isolates, those determined to not contain *bla*_KPC_ within a copy of Tn*4401* that contained at least one complete inverted repeat region were excluded from further analysis. This was defined through TETyper analysis of transposon structure, which removed any isolate missing both terminal ends of the Tn*4401*b reference sequence (shown as deletions beginning at position 1 for left truncations, and ending at position 10006 for right truncations). This step filtered the dataset to 4657 isolates. Isolates that were detected to have numerous similar flanks were adjusted to remove artefactual flanking regions. These involved isolates in which Tn*4401* had very high coverage. Because the TETyper methodology uses a read number threshold for determining unique flanking sequences that does not vary with overall coverage (default: 10 reads), artefactual flanking sequences can be reported in these cases due to the same sequencing error occurring in multiple reads. This results in a pattern where an isolate has several almost identical flanks, with one flanking sequence having very high coverage, and the other flanking sequences having very low coverage and typically differing from the high-coverage flank by a single nucleotide. In these situations, the low coverage flanks were considered to be artefacts and removed from subsequent analysis, while the high coverage flank was considered as the “real” flanking sequence and retained. 33 isolates contained more than 7 TETyper variants (SNPs, deletions, or individual left or right flanks) and were subsequently excluded, as they were determined to likely be artefactual. A list of these isolates and their corresponding TETyper profiles is available in Supplementary Table S3. This filtering step brought the dataset down to 4624 isolates, which were then used as the globally distributed dataset for analysis. A list of the SRA accessions that comprise this dataset is available in Supplementary Table S4.

### Initial Distance Metric Calculation

Using the genomic variation data gathered from TETyper, three pairwise metrics were calculated to measure the level of evolutionary variation between isolates in regard to Tn*4401* structure and genomic context. These metrics were calculated via differences in the presence of variant types measured through TETyper, and formed the metrics of SNP distance, deletion distance, and flanking distance. Each metric was defined by the presence/absence of a variant between two isolates relative to the Tn*4401*b reference. For example, an isolate with the C8015T SNP compared to an isolate with no SNPs would have a SNP distance of 1, whereas an isolate with the C8015T SNP compared to an isolate with the T9663C SNP would have a distance of 2.

Each difference added a distance of 1, with the exception being heterozygous SNPs and single flanking differences. In cases where there were multiple copies of Tn*4401* in a single isolate with varying nucleotides at the same position, this would be reported as a heterozygous SNP by TETyper. If the heterozygous SNP of one of the Tn*4401* copies matched the nucleotide (either reference nucleotide with no SNP at the corresponding position, or homozygous SNP) of another isolate in a pair, the two isolates were considered to have a SNP distance of 0.5. For example, an isolate with the C8015Y heterozygous SNP (IUPAC Nucleotide Ambiguity Code; Y indicates C or T) compared to an isolate with the C8015T homozygous SNP would have a SNP distance of 0.5. Similarly, due to the nature of each isolate containing two flanking sequences (left and right of the transposon), situations in which a pair of isolates differed by only the left or right flanking region (but not both) were considered to have a flanking distance of 0.5, effectively treating each set of flanking region variants as a single difference. For example, if using 5bp flanking sequences, an isolate with the ATTTC (left) and ATCGT (right) flanking sequences compared to an isolate with the ATTTC (left) and GCCTT (right) flanking sequences would have a distance of 0.5. Isolates with multiple flanking regions different between them will also increase in distance based on this logic. For example, an isolate with the TTTTT (left) and TTTTT (right) flanking regions compared to an isolate with the ATTTC (left) and ATCGT (right), as well as the GCCTT (right) flanking regions would have a distance of 1.5.

Artefacts in which potential variation in SNP or flanking profiles was masked by a deletion were removed as a part of these calculations. For example, if an isolate contained a deletion that encompassed the location of a SNP present in an isolate that it was being compared with, this was not counted in the SNP distance calculation. Similarly, if a deletion truncated a left or right terminal end of Tn*4401*, the flanking genetic context could not be obtained due to the methodology of TETyper (17). In comparisons in which these deletions caused a perceived loss of a flanking variant, this was also not counted in the flanking distance calculation. These filters were also applied to the phylogenetic analysis seen below.

### Phylogenetic Analysis of Variant Frequency

In order to measure the relative evolutionary significance of the evolutionary events measured (SNPs, deletions, flanking variations), their relative frequencies were used as an approximation. As these relative frequencies are not known, a phylogenetic analysis was performed to identify recent clones containing *bla*_KPC_, where Tn*4401* variation is expected to have arisen through vertical evolution. Species-level phylogenies were first constructed for the top 10 most populous species in the global dataset, accounting for 4489/4624 (97%) isolates. These phylogenies were constructed using Snippy version 4.6.3, coresnpfilter version 0.2.0 and IQ-TREE version 2.3.6 (27–29). Snippy was used to generate core-SNP alignments for each species using the snippy-multi function with default parameters, which were then further processed using coresnpfilter, using a parameter of -c 0.95. These alignments were used to build phylogenetic trees using IQ-TREE with the MFP parameter to select the substitution model for 9 of the 10 species, with GTR+ASC being used for *K. pneumoniae* due to memory constraints associated with the large number of isolates.

From these phylogenies, the number of individual variants were calculated within recent clones predicted in each phylogeny, using Python 3.12.2 with the ETE-Toolkit version 3.1.3. Recent clones were identified using an approximate prediction of emergence after the discovery of *bla*_KPC_ in 1996 (30, 31). This was calculated by defining a recent clone as a phylogenetic clade emerging on a branch longer than a given threshold of SNPs/genome but containing at least 1 branch lower than the threshold. This threshold was calculated as the number of years between 1996 and 2018 (the year the ENA snapshot was created) multiplied by the mutation rate in SNP/genome/year for each species, an overview of which is shown in Table 1. Mutation rates were found through a literature search, with the mutation rate for the most evolutionarily related species in the dataset used when this rate could not be found in the literature.

**Table 1 –.**
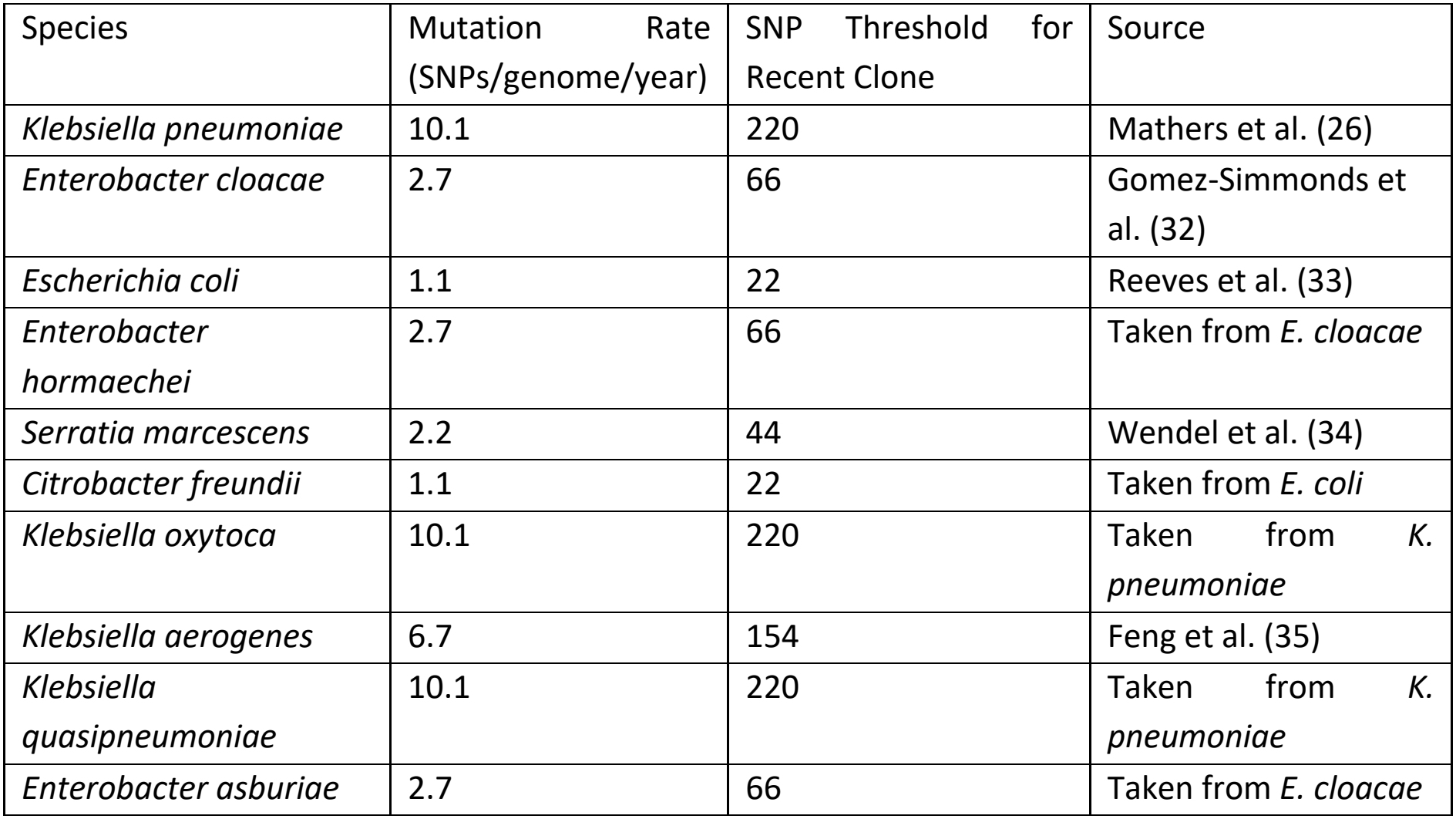
Mutation rates and SNP thresholds used for defining recently emerging clones for each species.

| Species | Mutation Rate (SNPs/genome/year) | SNP Threshold for Recent Clone | Source |
|---|---|---|---|
| *Klebsiella pneumoniae* | 10.1 | 220 | Mathers et al. (26) |
| *Enterobacter cloacae* | 2.7 | 66 | Gomez-Simmonds et al. (32) |
| *Escherichia coli* | 1.1 | 22 | Reeves et al. (33) |
| *Enterobacter hormaechei* | 2.7 | 66 | Taken from *E. cloacae* |
| *Serratia marcescens* | 2.2 | 44 | Wendel et al. (34) |
| *Citrobacter freundii* | 1.1 | 22 | Taken from *E. coli* |
| *Klebsiella oxytoca* | 10.1 | 220 | Taken from *K. pneumoniae* |
| *Klebsiella aerogenes* | 6.7 | 154 | Feng et al. (35) |
| *Klebsiella quasipneumoniae* | 10.1 | 220 | Taken from *K. pneumoniae* |
| *Enterobacter asburiae* | 2.7 | 66 | Taken from *E. cloacae* |

Using this data, a script was written to identify clones predicted to have recently emerged for each species and evaluate the number of SNP, deletion and flanking variants for each clone as a measure of the number of evolutionary events that occurred for each variant type. This involved first isolating predicted clones via the identified SNP thresholds for terminal branches. These clones were then isolated as separate trees, within which the number of unique SNP, deletion and flanking variants were enumerated as an approximation of the number of evolutionary events for each. Individual variants were enumerated for each variant type; however, the number of variant profiles were also enumerated for flanking variants. This was done due to the potential for an isolate lineage to “lose” a flanking sequence due to plasmid loss (36). This meant that the number of unique flanking sequences was counted as a separate measure to the number of unique flanking profiles, referring to the presence of multiple flanking sequences caused by multiple identified copies of a transposon in an isolate. The highest value between these two measures was kept as the number of flanking variants for each clone to best minimise artefacts caused by plasmid loss.

### Genomic Context Distance Calculation

These values were then used as the basis for weightings in the calculation of the genomic context distance metric, in which the prior three metrics of SNP, deletion and flanking distance were combined. The weightings for each metric were calculated by dividing the count of the variant for the metric with the highest number of variants by the counts of the variant of interest for each metric. This method was used to normalise the weightings to the most common variant type, so that the weightings could be more easily understood in relation to the importance of that variant type.

These values were then used as the basis for weightings in the calculation of the genomic context distance metric, in which the prior three metrics of SNP, deletion and flanking distance were combined (Equation 1).

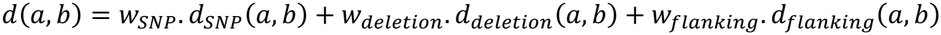

Where *d*(*a*,*b*) is the total pairwise distance between isolates *a* and *b*; *wᵢ* is the weight assigned to variant type *i*; and d*ᵢ*(*a*,*b*) is the pairwise distance computed for variant type *i* (SNP, deletion, or flanking region variant) between isolates *a* and *b*.

### Equation 1 – Genomic context distance calculation

Given *x*, and *y* are bacterial isolate sequences, we transform them by comparison to a reference *b* to obtain *T*(*x*; *b*), *Y*(*y*; *b*), where the transform considers the differences between *x* (or *y*) and the reference *b*. Then we calculate one of several standard differences between the transformed sequences, i.e., we compute *d_m_* (*T*(*x*; *b*), *Y*(*y*; *b*)). Our final distance metric is then a weighted sum of these, i.e. *d*(*x*, *y*) = ∑*m w_m_ d_m_* (*T*(*x*; *b*), *Y*(*y*; *b*)). By constructing it in this fashion we assure that the result is a mathematical distance metric (37).

Weightings were also tested using a +−10% sensitivity test, in which the weightings of SNPs and deletions were adjusted +-10% in relation to flanking differences (the most common variant type). This resulted in broadly similar networks being created (Supplementary Figure S1).

This combined metric was then used as the basis for creating networks of the isolates in the dataset, in which nodes were defined as isolates and edges were defined as the evolutionary distance between pairs of isolates, as measured via this metric. For nodes with distances of 0 to each other, a separate artificial value was added to each edge to prevent isolates with identical TETyper profiles from obscuring each other on the network. This was defined as the size of the cluster (the number of isolates with a 0 distance to each other) divided by the number of nodes in the largest cluster in the network, with the square root then taken of this ratio to form the number added. Force-directed networks were drawn in R using Igraph version 2.1.4 with the Kamada-Kawai layout algorithm to depict longer branches between isolates as being more evolutionarily distant (38). To aid interpretability, edges with values >5.043859649122807 in genomic context distance (1 deletion difference) were removed after generating the layout, to preserve the relationships between nodes. To understand the associations with different data attributes in how the networks were drawn, metadata from the ENA, accessed through the ENA snapshot publication, was overlayed onto the networks via node colouring, as were variant profiles identified from the TETyper analysis.

### Validation on Published Datasets

This overall methodology was then validated through the use of published *bla*_KPC_ outbreak datasets. These datasets needed to be outbreaks of *bla*_KPC_-positive bacteria, in which intracellular mobility of Tn*4401* had been identified and evolutionary relationships between isolates had been analysed. Two outbreak datasets were identified in the literature as suitable candidates for validation. These publications were: a smaller outbreak of *bla*_KPC_ in a hospital in North Carolina, USA, and a larger outbreak of *bla*_KPC_ in a hospital in Virginia, USA, labelled hereon as the *small outbreak* and *large outbreak* datasets respectively (7, 39). Isolates from the large outbreak dataset were deduplicated so that isolates from the same patient that presented identical TETyper results and metadata were excluded. These two datasets were used to construct networks using the aforementioned genomic context distance metric, which were then coloured by metadata and TETyper variant information to compare results between the published conclusions and the newly constructed networks. Lists of the SRA accessions that comprise these datasets are available in Supplementary Tables S5-6.

## Results

### Method Development

#### Phylogenetic Analysis of Variant Frequency

A dataset of 4624 globally distributed, whole-genome sequenced isolates containing bla_KPC_ within Tn*4401* was used for method development. This was comprised of all publicly available short-read sequenced isolates containing *bla*_KPC_ from a 2018 snapshot of the ENA, filtered to contain only *bla*_KPC_ within Tn*4401*, hereon referred to as the “global dataset”.

To measure the evolutionary relationship between bacterial isolates via the genomic context of *bla*_KPC_, a novel distance metric was developed, referred to hereon as *genomic context distance*. This metric considers *bla*_KPC_ as the unit of inheritance and uses variation in and surrounding the Tn*4401* transposon to determine the corresponding evolutionary distance between isolates. The specific categories of genetic variation considered were: single nucleotide polymorphisms (SNPs) within Tn*4401*, deletions within Tn*4401*, and differences in the immediate flanking context of Tn*4401*.

These different types of variation are governed by different molecular processes (*e.g.* SNPs arise through single nucleotide mutation, and flanking differences typically arise through Tn*4401* transposition). They are therefore expected to occur at different rates. In order to determine appropriate weightings for the different types of genetic variation, we measured the relative frequency of each from the global dataset. This was achieved using chromosomal phylogenetic analysis to identify specific clones containing *bla*_KPC_ (where *bla*_KPC_ inheritance should be vertical) and determining the number of SNPs, deletions and flanking variations within each clone as a measure of how often each type of variation arises.

The majority of variants identified came from *Klebsiella pneumoniae* clones (Figure 1B). This is due to the high representation of *K. pneumoniae* in the global dataset, accounting for 3586/4624 (78%) isolates (Figure 1A). This resulted in the vast majority of variants counted coming from *K. pneumoniae* (Figure 1C).

**Figure 1 –.**
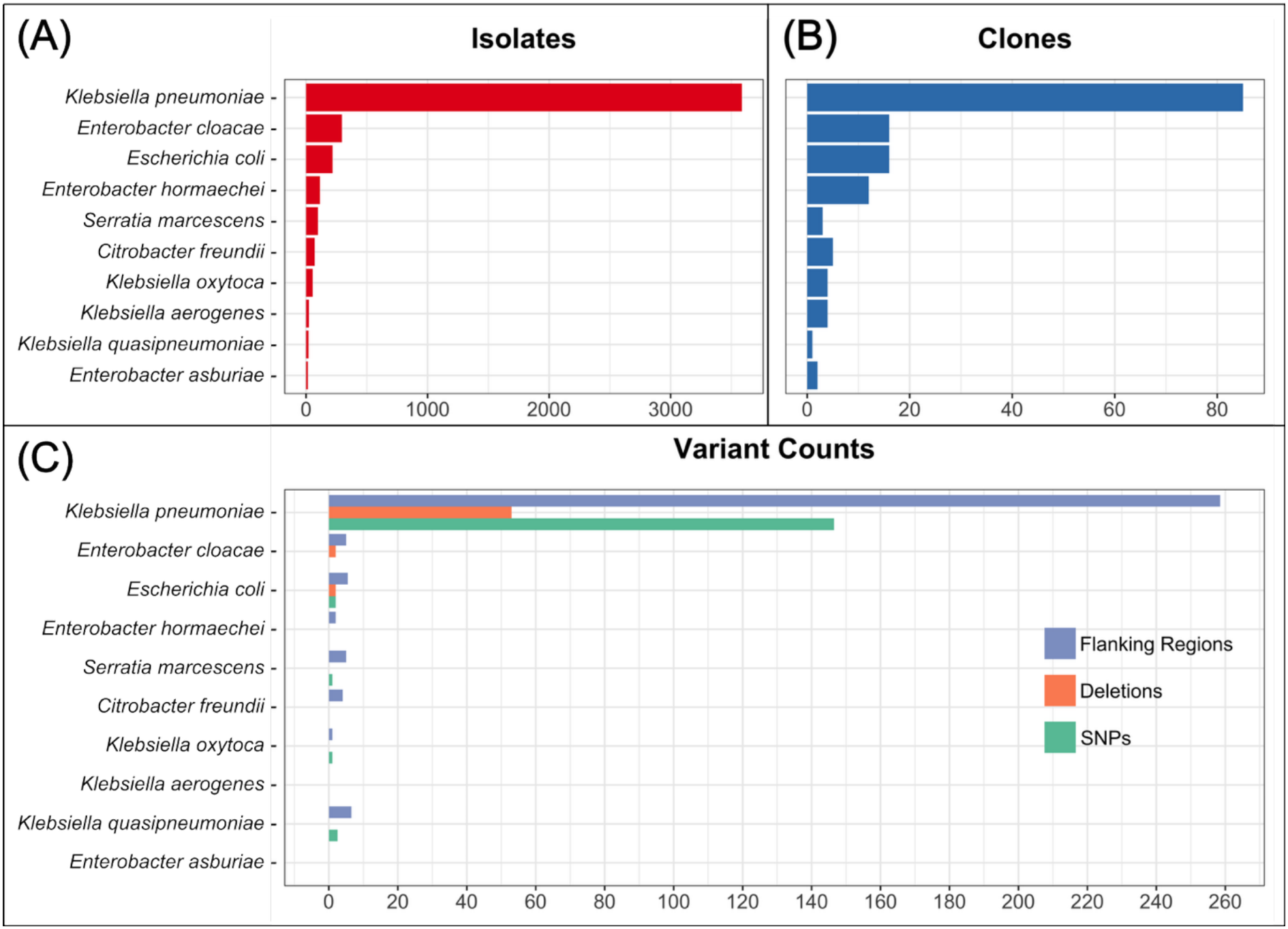
Distributions of: isolates, recently emerged clones, and evolutionary changes across species. (A) Bar graph showing the number of isolates in the global dataset represented by each species. (B) Bar graph showing the number of recently emerged clones identified in the global dataset represented by each species. (C) Bar graph showing the number of SNPs, deletions and flanking variations identified in each species.

Flanking variations served as the most frequent variant type (287.5 occurrences; Table 1). SNPs were the second most prevalent variant type (153 occurrences), followed by deletions (57 occurrences). Flanking variations were therefore approximately twice as common as SNPs and five times as common as deletions. Weightings were applied to represent the relative infrequency of deletions and SNPs when compared to flanking changes. We applied a weighting of 1 to flanking variations as a method of normalisation, and the corresponding weightings for SNPs and deletions were 1.9 and 5.0, respectively. Using these weightings, the genomic context distance for a pair of isolates can be calculated by determining the number of variants of each type, multiplying each by its corresponding weighting, and summing the result.

**Table 1 –.** Number of occurrences of each category of genetic variation and their weighting used to form genomic context distance.

| **Type of Genetic Variation** | **Number of Occurrences** | **Weighting** |
|---|---|---|
| SNP Variations | 153 | 1.9 |
| Deletion Variations | 57 | 5.0 |
| Flanking Variations | 287.5 | 1.0 |

#### Network Cluster Visualisation

Networks were used to visualise the relationships between isolates, with edges defined by genomic context distance. A force-directed layout was used to create a repulsion between nodes (like charged particles) between which the edges act like springs pulling parts of the network back together. Due to the nature of the distance calculation, pairs of isolates with identical *bla*_KPC_ genomic contexts were assigned distances of 0. This posed a problem because the layout algorithm places isolates with an edge length of 0 on top of each other, obscuring their relationship and any differences in metadata portrayed via node colouring. This was a particular issue in the global dataset, due to multiple, highly populated clusters of nodes with identical *bla*_KPC_ genomic contexts. Network visualisation therefore had to be adjusted to display these clusters of bacterial isolates with genomic context distances of 0.

To achieve this, clusters of isolates with distances of 0 to each other were repelled by a force scaled to the size of the cluster (Figure 2). For these nodes, we increase the repulsion force but note that in a tight group of *n* nodes separated by a notional distance 0, there are O(*n*^2^) edges pulling them together, so the repulsion force must be scaled to be proportional to the size of the group squared. We implement this in practice by increasing the notional distance for the respective edges, rather than by changing the underlying visualisation tool. This makes the method portable (to different toolsets and force-layout algorithms). Adding this repulsive force allowed for the visualisation of within-cluster variation in metadata without spuriously adding an additional arbitrary weight to all edges.

**Figure 2 –.**
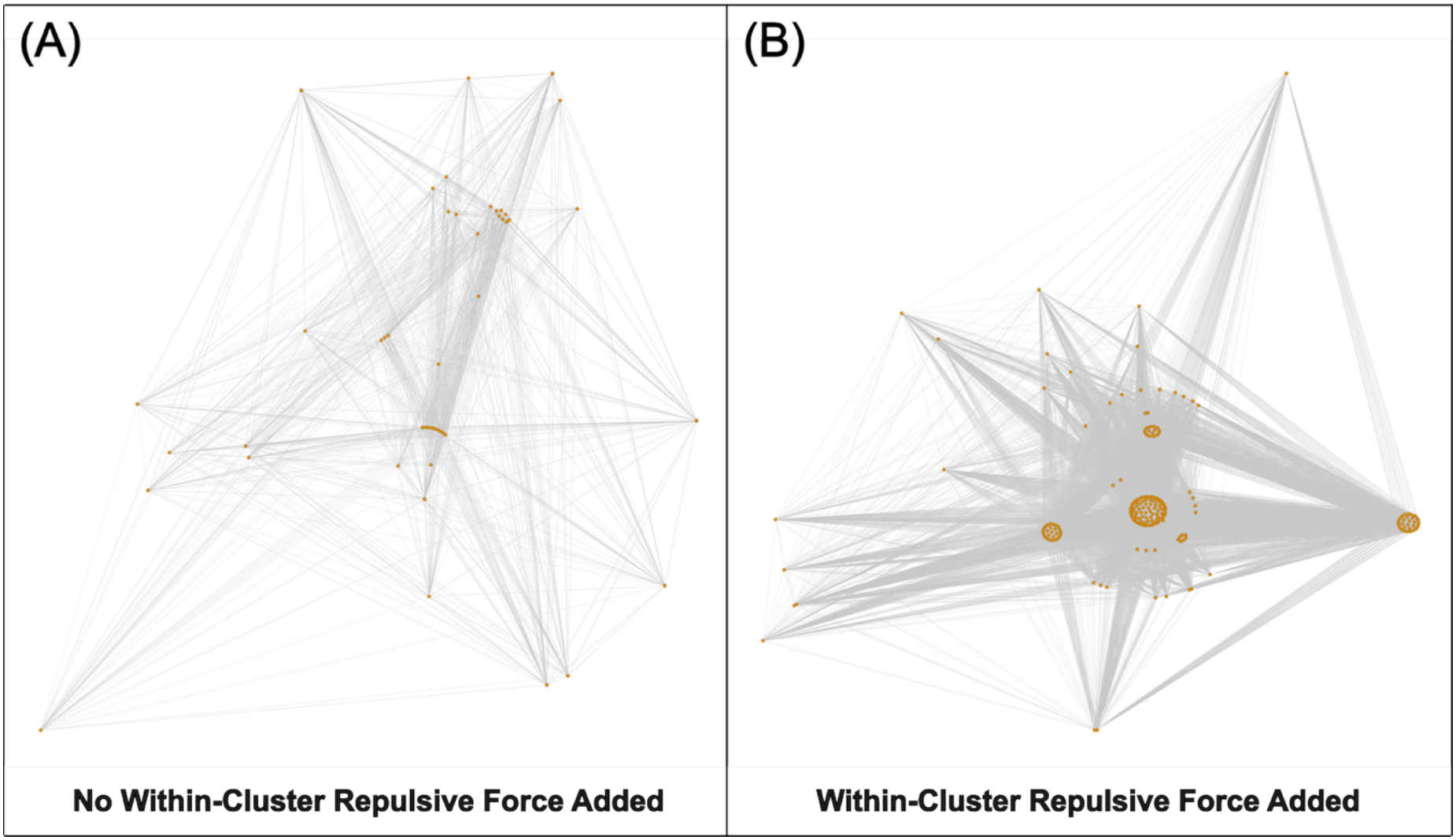
Force-directed networks of isolates, displaying the impact of adding a repulsive force to clusters of isolates with distances of 0 to each other. The large outbreak dataset was used to form both networks. (A) No repulsive force is added, with isolates with a distance of 0 being plotted on top of each other. All edges have been increased by 0.000000001, as the Kamada-Kawai layout algorithm cannot take edges ≤0. (B) Repulsive force added to clusters of isolates, scaled to the number of isolates in each cluster.

#### Application on a Global Dataset

Using the method established above, we investigated genomic relationships between isolates in the global dataset, to assess the ability of our approach to capture known genetic relationships and to visualise associations with *bla*_KPC_ epidemiology.

The nodes tended to cluster into groups based on Tn*4401* isoform, defined by deletions relative to Tn*4401*b, as shown in Figure 3A. The majority of isolates, approximately 51% (2379/4622), contained the Tn*4401*a isoform, defined by the deletion at coordinates 7020-7118 of Tn*4401*b (15). The Tn*4401*b isolates tended to vary more than isolates with the other isoforms, with several smaller groups being formed. This implies a higher degree of variation in SNPs and flanking regions when compared to the other isoform-based clusters, consistent with Tn*4401*b being the ancestral structure (16, 17).

**Figure 3 –.**
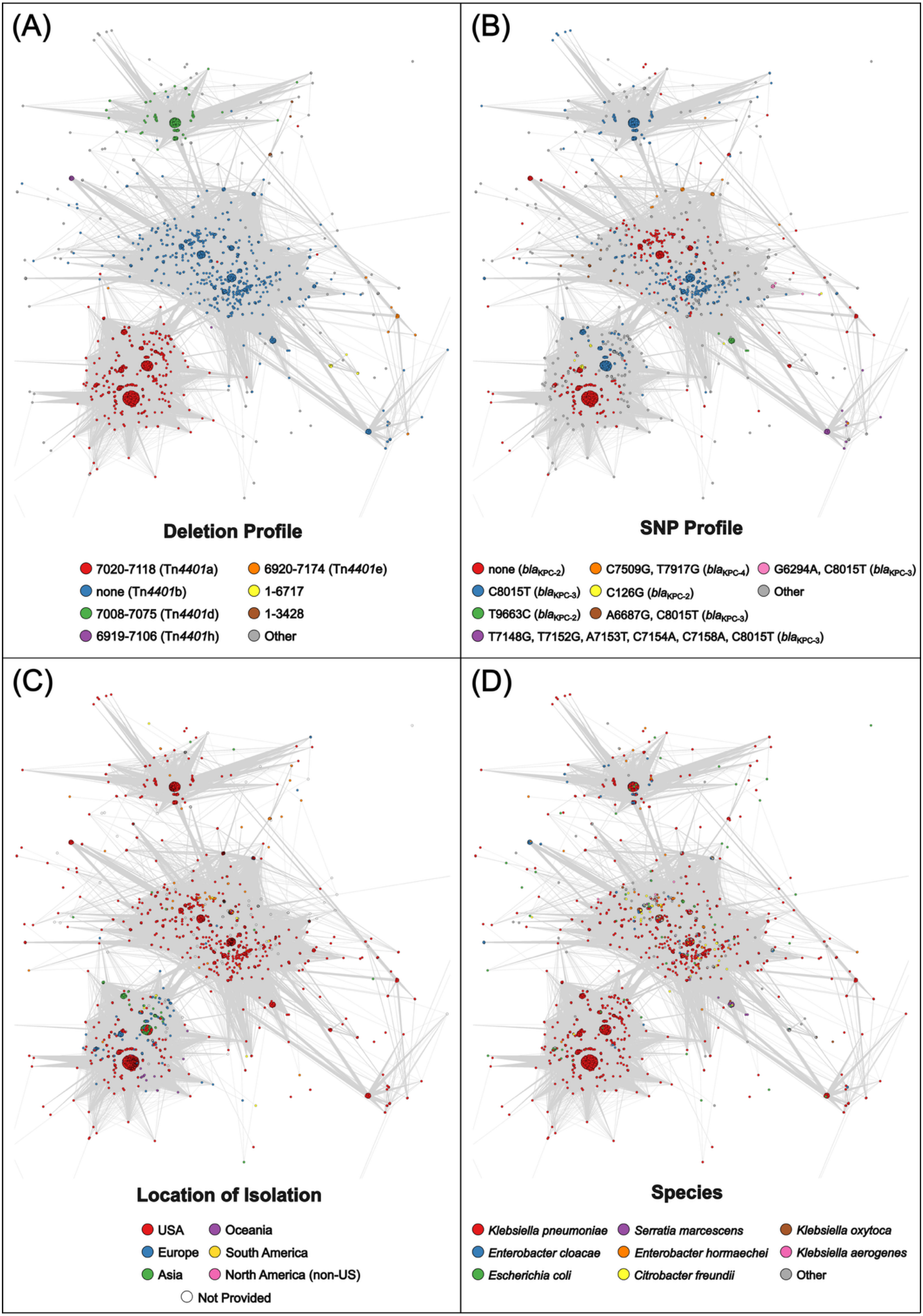
Force-directed network of isolates in the global dataset, with nodes representing individual isolates and edges representing genomic context distance. The network was constructed using the Kamada-Kawai layout algorithm, with edges with distances approximately >5 in genomic context distance (1 deletion) removed after layout generation to aid interpretability. The network is cropped for readability; uncropped coloured versions are shown in Supplementary Figure S2. The most common attributes for each panel are coloured defined as representing >20 isolates, with the remaining isolates collapsed into “Other”. (A) Nodes are coloured according to their deletion profile identified using TETyper. Deletion profiles corresponding to known Tn4401 isoforms are noted in brackets. (B) Nodes are coloured according to their SNP profile identified using TETyper. SNP profiles corresponding to known blaKPC alleles are noted in brackets. (C) Nodes are coloured corresponding to each isolate’s location, identified from the metadata provided. USA isolates have been provided with state-level information if available, while remaining isolates are shown at continent-level. Nodes for isolates without provided location information are transparent. (D) Nodes are coloured corresponding to each isolate’s species, identified from the metadata provided in (20).

Colouring by SNP further segments these isoform-based clusters, with the SNP profiles often defining smaller groups within each larger cluster (Figure 3B). This explains some of the genetic diversity displayed among Tn*4401*b and Tn*4401a* isolates in particular, as 57 and 59 distinct SNP profiles are present within each isoform cluster respectively. Most isolates had either no SNPs, or a single C8015T SNP, the presence of which is indicative of the *bla*_KPC-3_ allele, while the ancestral allele found in the reference Tn*4401*b is *bla*_KPC-2_. 33% (475/1457) of Tn*4401*b isolates had no SNPs and 55% (800/1457) had the C8015T SNP, while 65% (1537/2379) of Tn*4401*a isolates had no SNPs and 30% (718/2379) had the C8015T SNP.

The geographic distribution of isolates presented in this network demonstrates that there is some clustering by geographic location (e.g. in isolates from Asia), consistent with a level of shared evolutionary history in isolates that are geographically close together (Figure 3C). For other geographic locations (e.g. South America), isolates are more spread out across the network, implying a wide variety of distinct genomic contexts for *bla*_KPC_ within single geographic locations. Isolates from the USA accounted for approximately 65% (2783/4264) of the dataset and approximately 12% (566/4624) of isolates contained no location information.

The ability to investigate clustering by species was somewhat limited by the high proportion of *K. pneumoniae* in the dataset, accounting for approximately 78% of isolates (3585/4624). For other species, some showed clear clustering (*e.g. S. marcescens*), while most were spread across the network (*e.g. Enterobacter sp.*, *E. coli*; Figure 3D). This implies a high degree of horizontal gene transfer, as there is not a clearly defined correlation between species and node grouping. Where the same species cluster together, this may be explained by clonal expansion. This is particularly evident in isolates with Tn*4401*a, which displays a less widespread distribution of species than isolates with Tn*4401*b. This could be due to the common presence of Tn*4401*a in *K. pneumoniae* ST258, which is a pandemic clone (40). The higher degree of variation in Tn*4401*b host species could also be due to it being the ancestral isoform of Tn*4401*, giving a longer timeframe to mobilise between species (16). Across Figure 3, this methodology was able to be used to produce networks with relationships between isolates typically correlating with both the variant information used to build the algorithm, as well as the metadata associated with each isolate.

### Validation

#### Method Validation using a Small Outbreak Dataset

To assess the ability of this method to accurately depict evolutionary relationships, we applied it to a previously described small *bla*_KPC_ hospital outbreak where manual analysis was used to determine evolutionary relationships between outbreak isolates (39). This study concluded that the two initially defined outbreaks were in fact one continuous outbreak, supported by phylogenetic analysis. *bla*_KPC_ was mobilised via horizontal gene transfer and located on a Tn*4401*b transposon in most outbreak isolates, with one isolate containing *bla*_KPC_ on a Tn*4401*d transposon.

This dataset was used to form a network based on genomic context distance (Figure 4). Figure 4A shows the isolates coloured by the initially identified outbreaks (39). Our network visualisation shows that isolates from the two outbreaks are interspersed, supporting the conclusion that the two outbreaks were genetically related and therefore represented one continuous outbreak.

**Figure 4 –.**
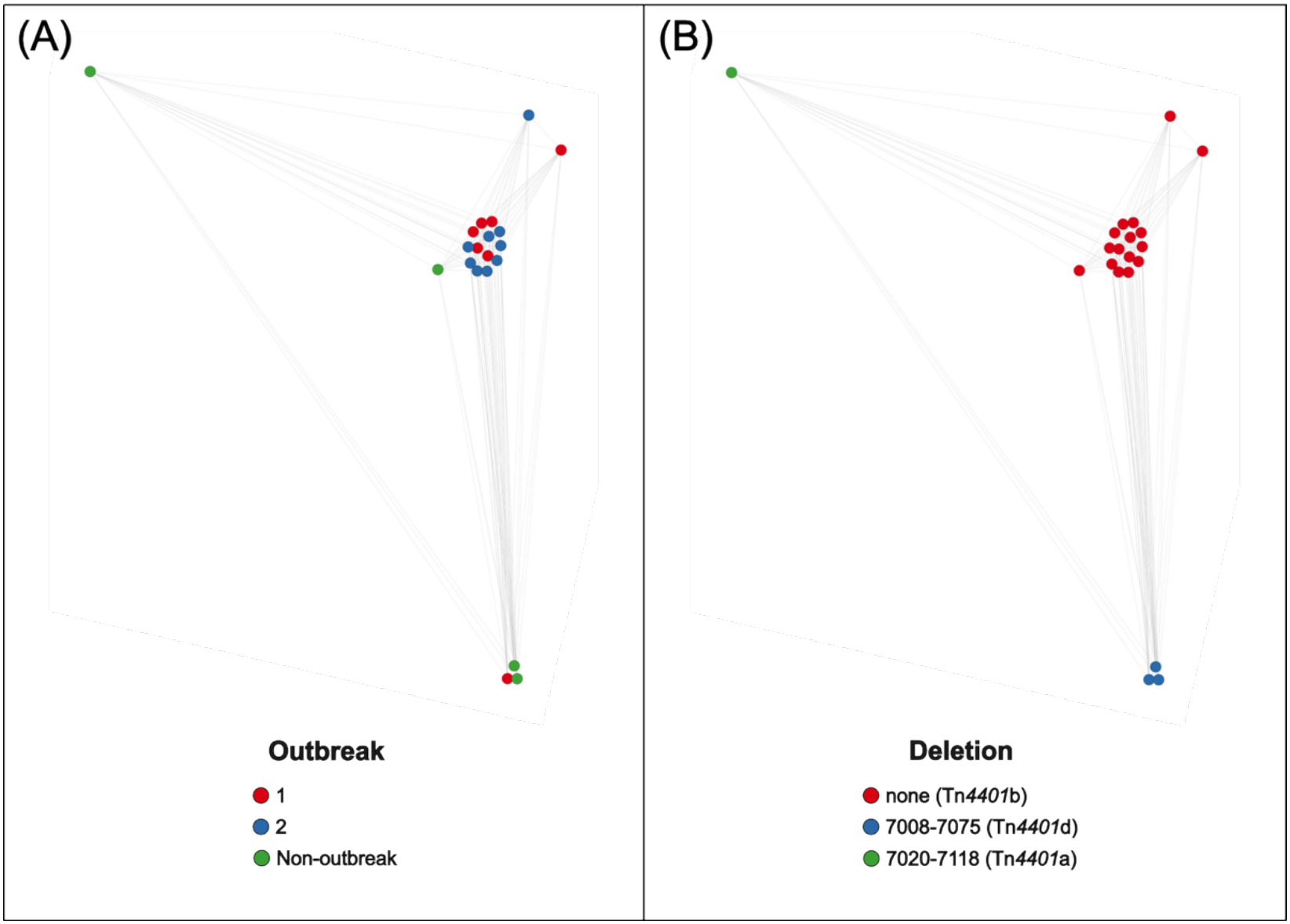
Force-directed network of isolates in the small outbreak dataset, with nodes representing individual isolates and edges representing the evolutionary distance between isolates, calculated as genomic context distance. The network was constructed using the Kamada-Kawai layout algorithm. (A) Nodes are coloured corresponding to each isolate’s origin as a part of two initially defined outbreaks, identified from the metadata provided (39). (B) Nodes are coloured corresponding to their deletion profile identified using TETyper. Deletion profiles corresponding to known Tn*4401* isoforms are noted in brackets.

The clustering of the dataset can be further explained in Figure 4B, where isolates are coloured by deletion profiles. These deletions correspond to Tn*4401* isoforms, presenting a similar pattern to the global dataset network presented in Figure 3A, in which isolate clusters are primarily defined by Tn*4401* isoform. This also demonstrates the clustering of an isolate from outbreak 1 with non-outbreak isolates, shown at the bottom of Figure 4A. This is caused by the shared presence of Tn*4401*d, as previously described (39). This methodology was successfully able to replicate key findings from the publication, validating its ability to cluster together isolates based on shared *bla*_KPC_ genomic context.

#### Method Validation using a Large Outbreak Dataset

Similarly to the small outbreak dataset, another larger published hospital outbreak dataset was used to test this method’s ability to replicate known relationships between isolates. This dataset included 281 isolates and involves a complex outbreak of *bla*_KPC_, in which the gene was being mobilised via Tn*4401*, Tn*4401* nested within Tn*2*-like elements, as well as horizontal gene transfer via conjugative plasmids (7). Isolates from the same patient with identical *bla*_KPC_ genomic context and metadata were deduplicated, with 201 isolates remaining. Our method was applied to the dataset to construct a network (Figure 5). The majority of isolates were represented by 4 large clusters, labelled i-iv. Cluster i contained 40% of the dataset (80/201 isolates), cluster ii contained 14% of the dataset (29/201 isolates), cluster iii contained 12% of the dataset (25/201 isolates), and cluster iv contained 7% of the dataset (15/201 isolates).

**Figure 5 –.**
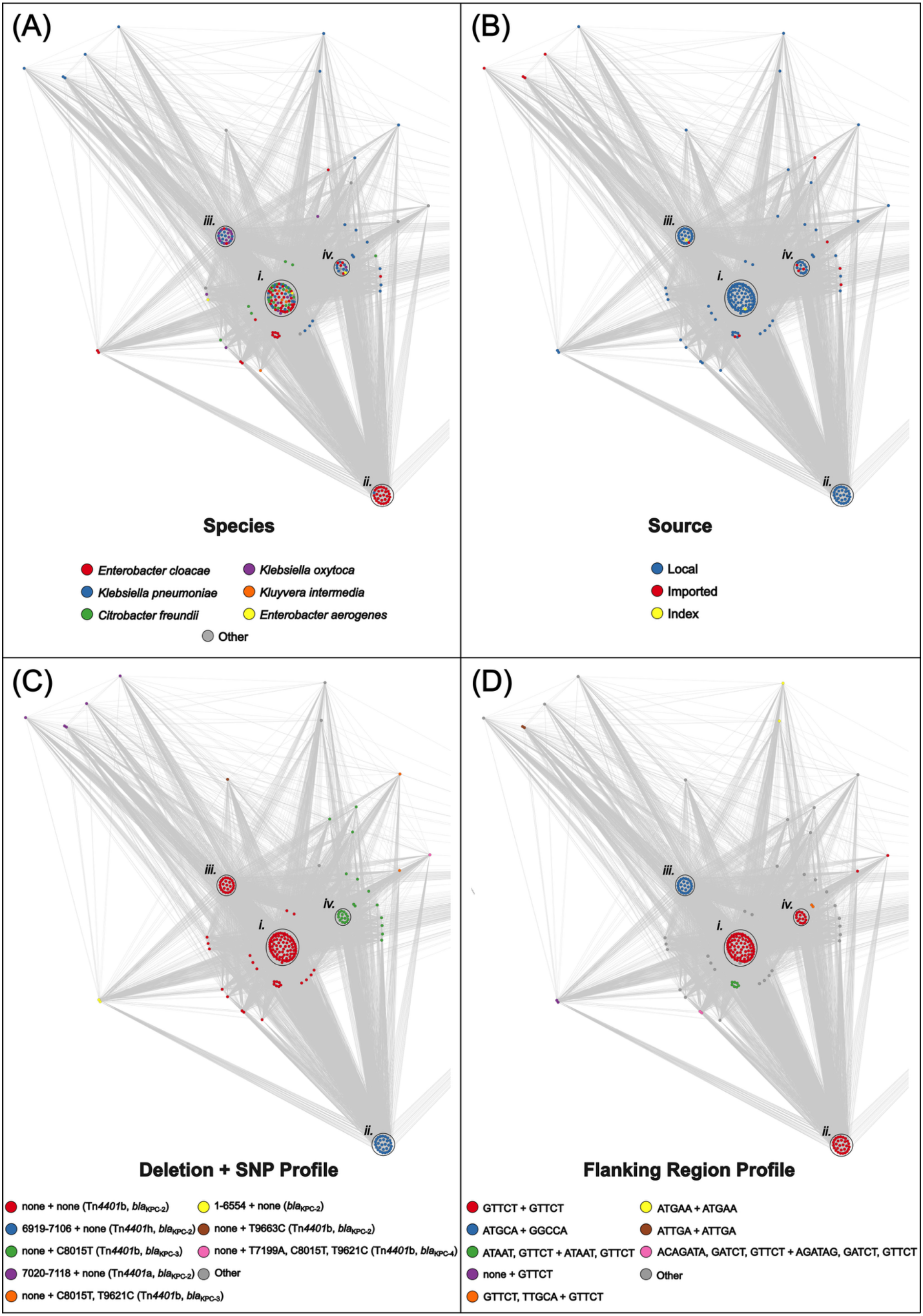
Force-directed networks of isolates in the large outbreak dataset, with nodes representing individual isolates and edges representing the evolutionary distance between isolates, calculated as genomic context distance. The network was constructed using the Kamada-Kawai layout algorithm. The network is cropped for readability; uncropped coloured versions are shown in Supplementary Figure S3. Node clusters referenced in the text are labelled left of each cluster. The most common attributes for each panel are coloured defined as representing >2 isolates, with the remaining isolates collapsed into “Other”. (A) Nodes are coloured corresponding to each isolate’s species, identified from the metadata provided (B) Nodes are coloured corresponding to each isolate’s source, identified from the metadata provided. “Imported” refers to isolates from patients with no prior admission to the hospital with a carbapenem-resistant Enterobacteriaceae infection identified prior to, or within 48 hours of admission. “Index” refers to isolates taken from the index patient. “Local” refers to the remaining isolates (7). (C) Nodes are coloured corresponding to their combined deletion and SNP profile identified using TETyper. Profiles are indicated in a “SNP + deletion” format, with multiple variants of either separated by comma. (D) Nodes are coloured corresponding to their flanking region profile identified using TETyper. Flanking regions are indicated in a “left + right” format, with multiple sequences on either side separated by commas. Flanking regions are analysed as sequences of 30bp but are displayed here by the first 5bp (for right flanking sequence) or last 5bp (for left flanking sequence) of each flanking sequence for readability, with additional nucleotides used to differentiate between flanking regions with the same 5bp.

Figure 5A displays the isolates coloured by species, as reported in (7). Clusters ii and iii have low species diversity, consistent with clonal expansion. In contrast, clusters i and iv display a high level of diversity in host species. This could imply that clusters i and iv are driven primarily through HGT, rather than clonal expansion.

Figure 5B shows the inferred source of acquisition for each isolate in relation to the hospital (7). Notably, the larger clusters in the network are composed of almost entirely locally-acquired isolates. Two of these clusters (i and iii) also contain isolates taken from the index patient, implying that they arose from this initial introduction of *bla*_KPC_. The increased genetic diversity of the imported cases when compared to local cases can also be seen in this network, particularly in the imported cases shown in the top left of the network. This supports the view that they are separate, unrelated cases of *bla*_KPC_, not involved in the larger identified transmission clusters. Multiple imported cases do, however, cluster with local isolates, which could imply multiple separate introductions of *bla*_KPC_ to this hospital which then proliferated into separate transmission clusters. The exception is cluster iv, which has a high proportion of imported cases. This could represent a separate, common variant of *bla*_KPC_ circulating outside the hospital at the time of the outbreak. There are also several local isolates which do not form clusters with any other isolates, consistent with new genetic variation arising during the outbreak. This supports the view that this outbreak was heavily driven by MGE-based diversity in *bla*_KPC_ genomic context (7).

Figure 5C displays the distinct clustering of isolates based on combined deletion and SNP profile information. Figure 5D adds to this, displaying the flanking region profile information. Cluster iii represents isolates with the *bla*_KPC-2_ allele in the Tn*4401*b isoform and the ATGCA + GGCCA flanking profile, which is indicative of the pKPC_UVA02 plasmid, first identified in a *K. oxytoca* isolate from the index patient (7). Cluster i represents the *bla*_KPC-2_ allele in the Tn*4401*b isoform with the GTTCT + GTTCT flanking profile. This flanking profile is characteristic of Tn*4401* integrated into Tn*2*-like elements, a pattern which has been observed in multiple *bla*_KPC_ plasmids, including pKPC_UVA01 which was first identified in a *K. pneumoniae* isolate from the index patient (7). Cluster iv also represents Tn*4401*b integrated into a Tn2-like element, but with the *bla*_KPC-3_ allele. Cluster ii represents *bla*_KPC-2_ in the Tn*4401*h isoform (referred to in (7) as Tn*4401*novel-1), also integrated into a Tn*2*-like element (7, 41).

Figure 5 collectively displays the ability of this methodology to reconstruct findings from the dataset publication, resolving predicted transmission clusters and depicting a complex outbreak of *bla*_KPC_ across multiple distinct *bla*_KPC_ genomic contexts.

## Discussion

This study demonstrates a scalable methodology for tracking the evolutionary relationships between bacteria from an AMR gene-based perspective. Through the development and use of a novel *genomic context distance* metric, data gathered regarding variation in the genomic context of the *bla*_KPC_ gene can be used to analyse both intercellular and intracellular mobility of this gene across datasets of varying sizes with minimal manual interpretation required.

Genomic context distance was developed using data gathered on the relative frequencies of SNPs, deletions and flanking variations in *bla*_KPC_ genomic context. These frequencies have not previously been adequately characterised, although the importance of structural variation in plasmid evolution has been recognised. Structural rearrangements have been considered comparable to mutations in frequency, although difficult to measure due to HGT (42, 43). Furthermore, studies of plasmid structure have shown the importance of complex microevolution on plasmid evolution, as mutation and structural rearrangement of plasmids can drive AMR dissemination through the acquisition of conjugative machinery and accessory genes, as well as the development of multidrug resistance (44). Similarly, transposable element activity has been linked to AMR gene dissemination between plasmids and chromosomes, leading to an increased ability for AMR genes to horizontally transfer (45). The phylogenetic analysis performed in this study found that flanking variations were the most common genomic context variation, followed by SNPs, and then deletions. The relative frequency of flanking variations implies a high degree of mobility in the *bla*_KPC_ gene, as changes in flanking regions can be interpreted as transposition of Tn*4401*. From this, we can infer that the variation in flanking contexts develops at a higher rate than SNP or deletion variation.

Isolates across all networks tended to cluster according to deletion profile, often indicative of Tn*4401* isoform. This is to be expected due to the higher weighting of deletions in the formation of genomic context distance, but also follows expected evolutionary trends, as these isoforms are considered to be individual Tn*4401* evolutionary lineages (41). Similarly, within these clusters, isolates were often grouped together via SNP profile, also following the higher weighting of SNPs relative to flanking variations in genomic context distance. This demonstrates that the visualisation aspect of our methodology is able to accurately depict relatedness as measured via genomic context distance.

Scalability is a notable strength of this methodology, as all that is required is short-read, paired-end sequencing data for each isolate. All steps in the analysis workflow can be automated, without the need for intermediate manual interpretation. This allows for the entire methodology to be capable of functioning without any human interpretation guiding along the intermediate steps, providing scalability across a variety of datasets, as evident across the datasets of varying size and geographic distribution analysed in this study (Figures 3-5). This scalability also extends to all situations in which *bla*_KPC_ is actively mobile, including those with high levels of MGE activity. The gene-based nature of this approach allows for analysis to be performed without the intermediate requirement of plasmid identification or phylogenetic analysis.

A gene-based approach is not always necessary, however, as many situations may find that whole-genome level or plasmid-level analysis is sufficient (46, 47). Many AMR outbreaks are driven by clonal expansion or plasmid mobility and in these cases, existing approaches may be adequate. Where intracellular mobility is at play, a combination of whole-genome, plasmid-based and gene-based analysis may be ideal to gain the highest level of resolution (7, 39). Previous work has also been published to track mobile *bla*_KPC_ using a plasmid replicon typing and transposon typing approach (19). However, it is designed to detect specific mobilisation events, not to depict relationships across all isolates. While this methodology has not been designed to be scalable to large, globally-distributed datasets, it has demonstrated capability for detecting *bla*_KPC_ MGE-mediated mobility. Future adoption of the methodology we present in this publication could involve the use of these previously published methodologies in combination.

A limitation of this methodology is its reliance on short-read data. The choice to use short-read data was made based on the availability of suitable datasets for method development and validation, as well as the availability of tools optimised for short-read data. This limited the accurate reconstruction of larger structures, preventing the analysis of plasmids and larger transposon structures, such as the Tn*4401*-Tn*2*-like element structure found in the large outbreak dataset (7). This becomes particularly limiting when variation is found at genomic locations greater distances away from the gene of interest, as short-read data cannot be accurately used to discern the structure of the larger genomic structures required for the analysis of variation (48). Future studies should adapt similar genomic-context based distance calculations for long-read data which will allow for a higher level of resolution in analysis of larger genomic structures and regions (7, 48). Similarly, current analysis has been limited to *bla*_KPC_ only, however, future analysis would be well informed to adapt this toward other highly mobile AMR genes, particularly genes encoding for ESBLs and carbapenemases, due to their prevalence, contribution to AMR-associated morbidity, and association with MGEs (15, 49).

## Conclusion

In conclusion, the genomic context distance metric presented here serves as a proof-of-concept for depicting relationships between isolates based on shared *bla*_KPC_ genomic context. It represents a scalable methodology that is capable of use with both larger, globally-distributed datasets, as well as smaller, outbreak datasets. Phylogenetic analysis informed the weightings that were used to calculate genomic context distance, using the frequency of the variants of SNP, deletion and flanking changes to measure their relative evolutionary significance in the metric. The approach presented here serves as a useful tool for future research into the genomic epidemiology of AMR genes, in a way that is scalable and adaptable across epidemiological settings to further our understanding of AMR emergence and dissemination.

## Data Summary

Code for calculating distances, weightings and networks is available on GitHub: github.com/maxmdk/genomic-context-distance

## Author Contributions

Conceptualisation; MDK, AES. Data Curation; MDK. Formal Analysis; MDK. Investigation; MDK. Methodology; MDK, MR, BL, AES. Software; MDK, OW. Supervision; MR, BL, AES. Validation; MDK. Visualisation; MDK. Writing – original draft; MDK. Writing – review & editing; MDK, MR, OW, BL, AES.

