## Supplementary Figures for "A Scalable, Gene-Centric Framework for Tracking *bla*_KPC_ Dissemination"

### Supplementary Data

**Table S1 – List of $bla_{\mathrm{KPC}}$ allele sequences used for COBS search.**

**Table S2 – TETyper results from global dataset before filtering.**

**Table S3 – List of isolates excluded from the global dataset with reasoning.**

**Table S4 – Global dataset TETyper results and metadata per isolate**

**Table S5 – Small outbreak dataset TETyper results and metadata per isolate**

**Table S6 – Large outbreak dataset TETyper results and metadata per isolate**

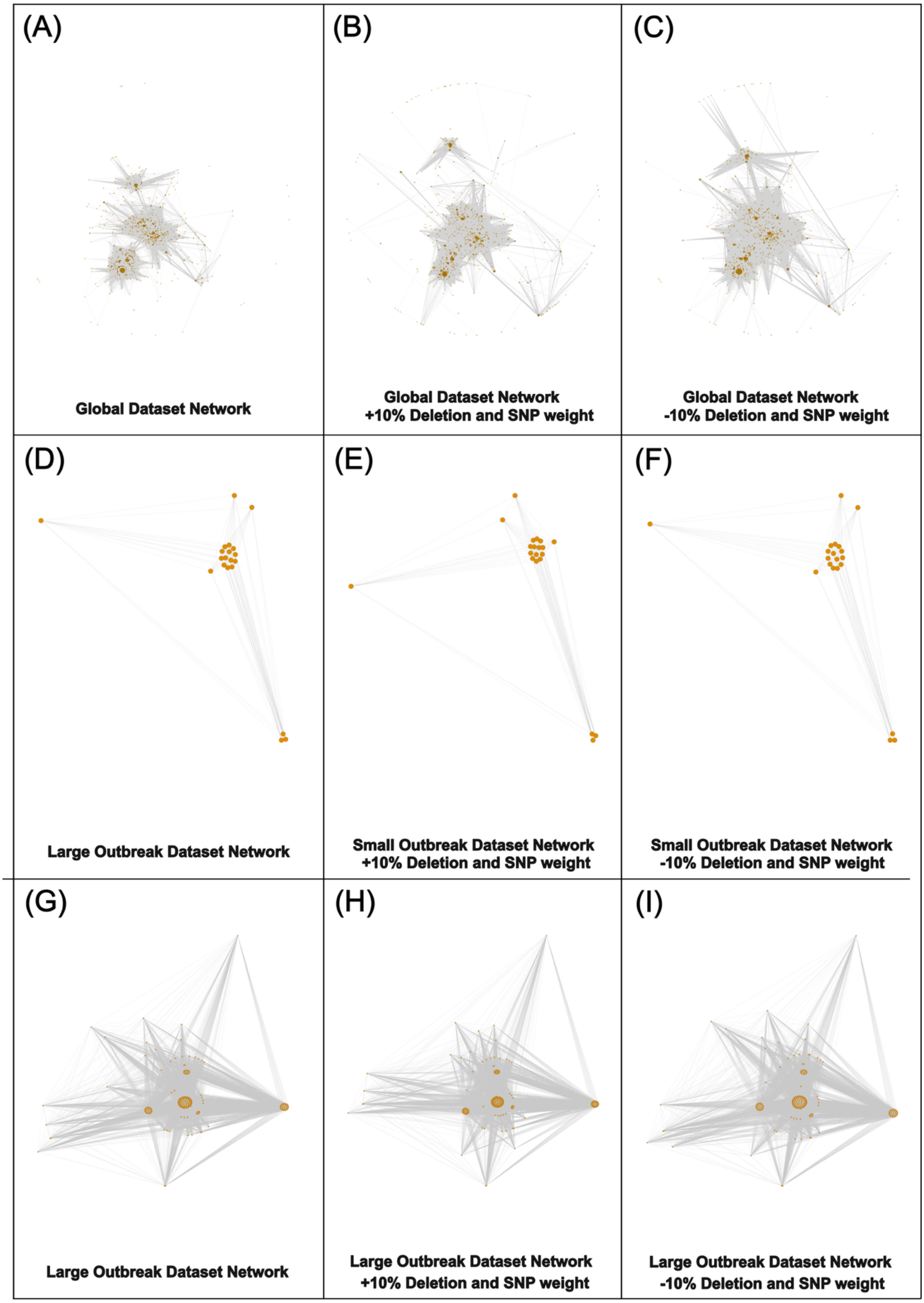


**Figure S1 – Results of sensitivity analysis in which the weights of SNP and deletion variations were adjusted by +-10% relative to the weight of flanking variations.**

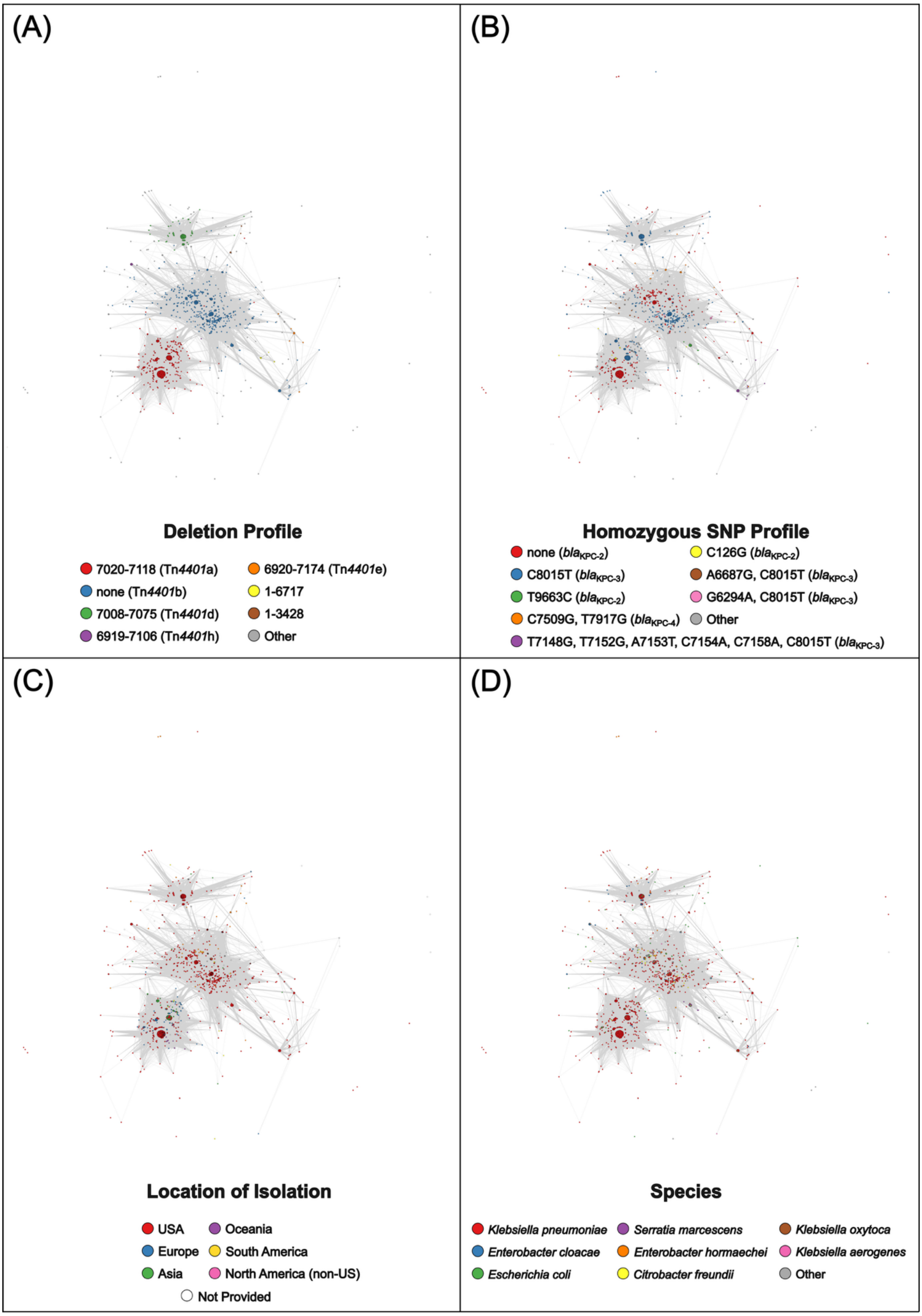



**Figure S2 – Global dataset networks shown in Figure 3 without being cropped.**

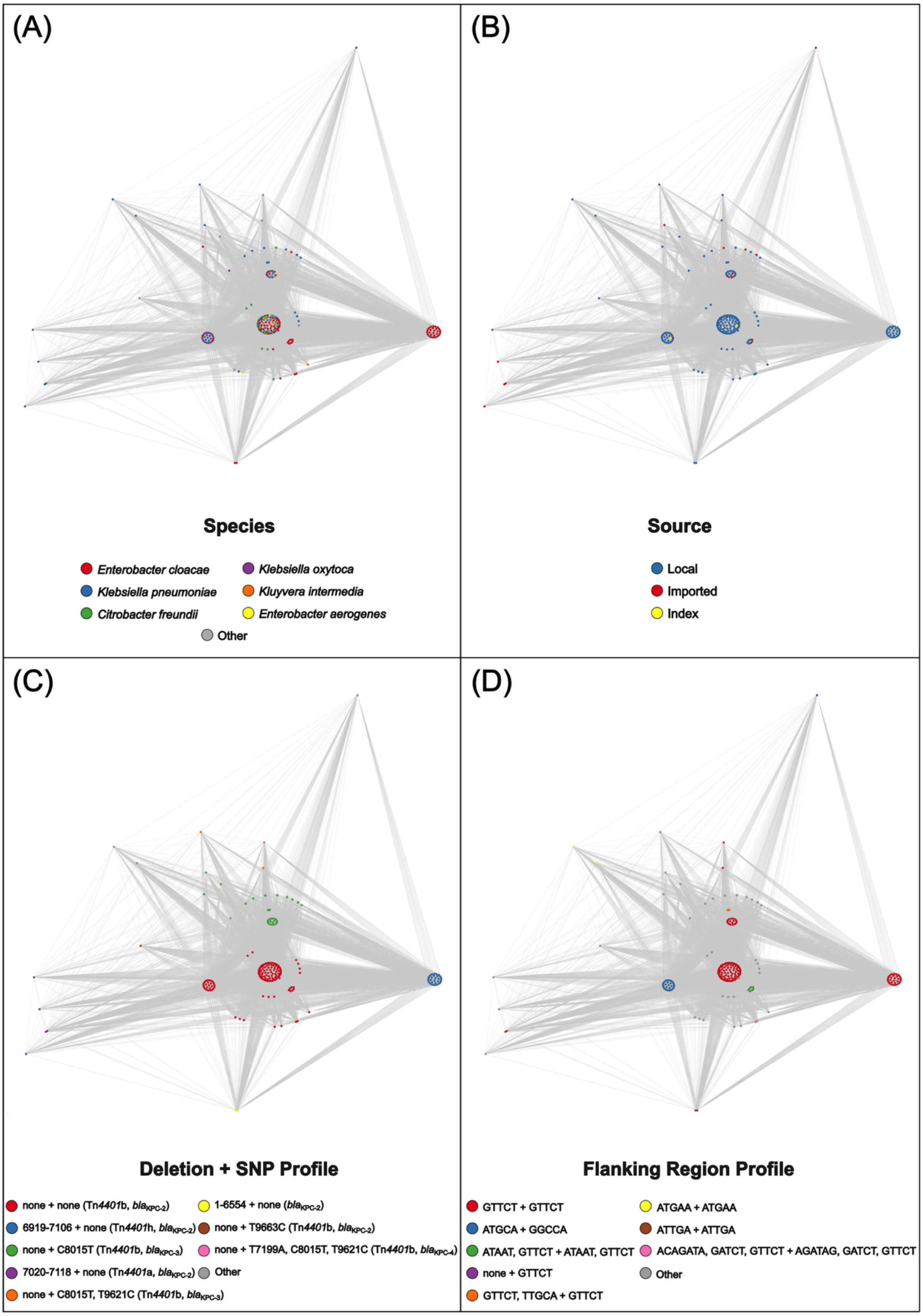


**Figure S3 – Large outbreak dataset networks shown in Figure 4 without being cropped.**
